# USF family transcription factors bridge sleep, metabolism and circadian rhythms across tissues

**DOI:** 10.64898/2026.12.04.771446

**Authors:** Nasa Sinnott-Armstrong, Kirsi-Marja Zitting, Brittany S. Leger, Torrey R. Mandigo, Jesse Valliere, Janneke C. Zant, Dalton Bannister, Ville Rantanen, Eeva Palomäki, Mackenzie J. Lind, Jarkko Soronen, Pirkka-Pekka Laurila, FinnGen, Satu Strausz, Samuli Ripatti, Henna-Kaisa Wigren, Manuel Rivas, Girish Melkani, Tarja Porkka-Heiskanen, James A. Walker, Tiina Paunio, Richa Saxena, Jonathan K Pritchard, Hanna M Ollila

## Abstract

Circadian rhythms coordinate sleep and metabolism through gene regulatory networks centered on canonical transcription factors, including CLOCK and BMAL1. Upstream stimulatory factors (USFs) are also basic helix-loop-helix transcription factors that bind the same motifs as CLOCK and BMAL1, but their independent role in circadian biology remains unclear. Here, we integrate statistical genetic, experimental, and human genomic analyses to show that USFs are conserved regulators of sleep and circadian rhythms with broader effects on metabolic function and sleep architecture. In mice, knockout of *Usf1* reduced circadian amplitude and disrupted sleep architecture, resulting in increased non-rapid eye movement sleep, reduced wakefulness, and increased vigilance state transitions. In *Drosophila*, both whole-body and neuron-specific disruption of *Usf* reduced behavioral rhythmicity and fragmented sleep, demonstrating circadian regulation effects through conserved neuronal pathways. In humans, USF family members displayed rhythmic gene expression across multiple tissues, with peak expression occurring just prior to *CLOCK* and *BMAL1*. Consistent with these findings, common genetic variation at *USF1* and *USF2* was associated with insomnia, and USF binding sites were enriched for the heritability of sleep and circadian traits. Allele-specific USF binding at the circadian *PER1* and metabolic *FTO* loci further linked USF-mediated regulation to both sleep and metabolic pathways. Together, these findings identify USFs as pleiotropic transcriptional regulators that connect circadian timing with organismal physiology across species.

## Introduction

Circadian rhythms constitute a fundamental, evolutionarily conserved regulatory mechanism essential for homeostasis and response to environmental changes. Circadian rhythms are governed by the core circadian clock, which is regulated by basic helix-loop-helix (bHLH) transcription factors. Entrained by environmental *Zeitgebers* such as light, food intake, and temperature, the canonical transcription factors CLOCK and BMAL1 heterodimerize to activate the expression of *Period* (*PER*) and *Cryptochrome* (*CRY*) repressors, generating a self-sustaining ∼24-hour transcriptional-translational feedback loop (*1*). Beyond this core oscillator, CLOCK:BMAL1 complexes drive the rhythmic expression of downstream targets governing metabolic, immune, and hormonal systems (*1*, *2*). CLOCK:BMAL1 exerts much of this transcriptional control through E-box regulatory elements. However, E-boxes are recognized by several other bHLH transcription factors, raising the possibility that additional E-box-binding factors interact with or modulate canonical circadian transcription.

Upstream stimulatory factor genes (USFs) are basic-helix-loop-helix transcription factors originally discovered through their role as regulators of lipid levels and adiposity traits in humans (*3*). The USF family comprises three paralogs, USF1, USF2, and USF3. USF1 and USF2 are closely related and well-characterized E-box-binding transcription factors that can act as homo- or heterodimers, whereas USF3 remains considerably less functionally characterized. A similar distinction exists in mice, where Usf1 and Usf2 are the two extensively characterized canonical USF transcription factors, while Usf3 is also annotated but remains much less studied. In contrast, Drosophila melanogaster has a single Usf gene with shared orthology to mammalian USF1 and USF2. This difference in the transcription family organization across species provides a complementary experimental framework: the mouse model allows us to investigate the specific contribution of Usf1, whereas perturbation of the single Usf gene in Drosophila broadly tests whether USF-dependent regulation of sleep and circadian rhythms represents a conserved function of the family.

Previous work has shown that *USF1* variants affect risk for familial hyperlipidemia (*3*). In addition, earlier work by us and others has identified associations with lipid levels, protection from high-fat diet-induced adiposity, and increases in mitochondrial metabolism (*4*, *5*). A particularly intriguing link of *USF1* to circadian regulation emerged from genetic studies of the ClockΔ19 mutant mouse (*6*). Shimomura et al. identified Usf1 as a genetic modifier of the Clock mutant phenotype, with increased Usf1 expression in suppressor strains and moderate experimental overexpression of Usf1 partially restoring behavioral circadian rhythmicity. Mechanistically, USF1 and CLOCK:BMAL1 recognize overlapping E-box regulatory elements, suggesting that increased USF1 activity can compensate for impaired CLOCK:BMAL1 function. This finding made USF1 a particularly compelling entry point for investigating whether the USF family has a broader role in sleep and circadian regulation. In the same study, Usf1 knockout mice showed reduced amplitude of locomotor rhythms in constant darkness, without a change in circadian period (*6*). However, these studies examined USF1 primarily as a modifier of Clock deficiency, and whether USF1 itself regulates sleep architecture, either through altered expression or loss of function, is still unknown (*6*).

Large-scale genome-wide association studies (GWAS) have previously characterized the genetic architecture of sleep traits, including identifying 554 loci associated with insomnia (*7*) and 351 loci affecting chronotype (*8*), including variants at the core circadian clock genes *PER* and *CRY*. Insomnia and chronotype display significant shared genetic architecture with sleep regulation, but interestingly also share variants with lipid metabolism and cardiometabolic disease traits. For example, we recently discovered *CRY2* and melatonin receptor 1B (*MTNR1B*) as regulators of diurnal glucose rhythms across the day (*9*). Furthermore, the disruption of circadian rhythms or sleep homeostasis and the resulting metabolic consequences have been observed in humans via shift work and insomnia and demonstrated experimentally in model organisms. This alteration is considered a pivotal mechanism connecting rhythm dysregulation to impairments in metabolism and stress response, increasing the risk of cardiometabolic diseases (*10–13*).

Here, we test whether USF transcription factors contribute directly to sleep and circadian regulation across species. We first examine the consequences of *Usf1* deficiency in mice, motivated by its previous identification as a modifier of the Clock mutant phenotype but the absence of any characterization of its role in sleep. We then test conservation of *Usf* function in *Drosophila* and extend the analysis across *USF1*, *USF2*, and *USF3* using human genomic and transcriptomic data. Finally, we test whether USF binding sites contribute to the shared genetic architecture of sleep, circadian and metabolic traits. Collectively, these findings support the complexity of inter-tissue signaling in maintaining organismal rhythms and establish USFs as key drivers of the shared genetic architecture observed between sleep and complex human diseases.Results

Previous genetic studies identified increased *Usf1* expression as a suppressor of the Clock mutant circadian phenotype, suggesting that USF1 can interact functionally with the canonical circadian clock. However, the contribution of USF1 to sleep regulation itself has not been characterized. We therefore examined sleep architecture in *Usf1*-deficient mice.

### *Usf1^-/-^* mice sleep more but have fragmented sleep

We and others have previously shown that Usf1*-*deficient mice exhibit reduced physical activity (*5*, *6*), raising the additional possibility that this phenotype could reflect altered sleep architecture. To test this possibility, we quantified sleep using electroencephalography (EEG) and electromyography (EMG; **Fig. 2**). In agreement with the earlier findings, cosinor analysis revealed a significant reduction in wake rhythm amplitude across genotypes (P = 0.0089), with both *Usf1* heterozygous and knockout animals showing substantially dampened oscillations relative to wild-type mice. Consistent with these findings, *Usf1*⁻*^/^*⁻ mice spent a greater proportion of time in non-rapid eye movement (NREM) sleep, as well as less time awake (**Fig. 2a-b**). Rapid eye movement (REM) sleep duration was unchanged (**Fig. S1**). As expected for nocturnal animals with polyphasic sleep, these differences were most evident during the dark phase, when wake predominates.

**Figure 1.**
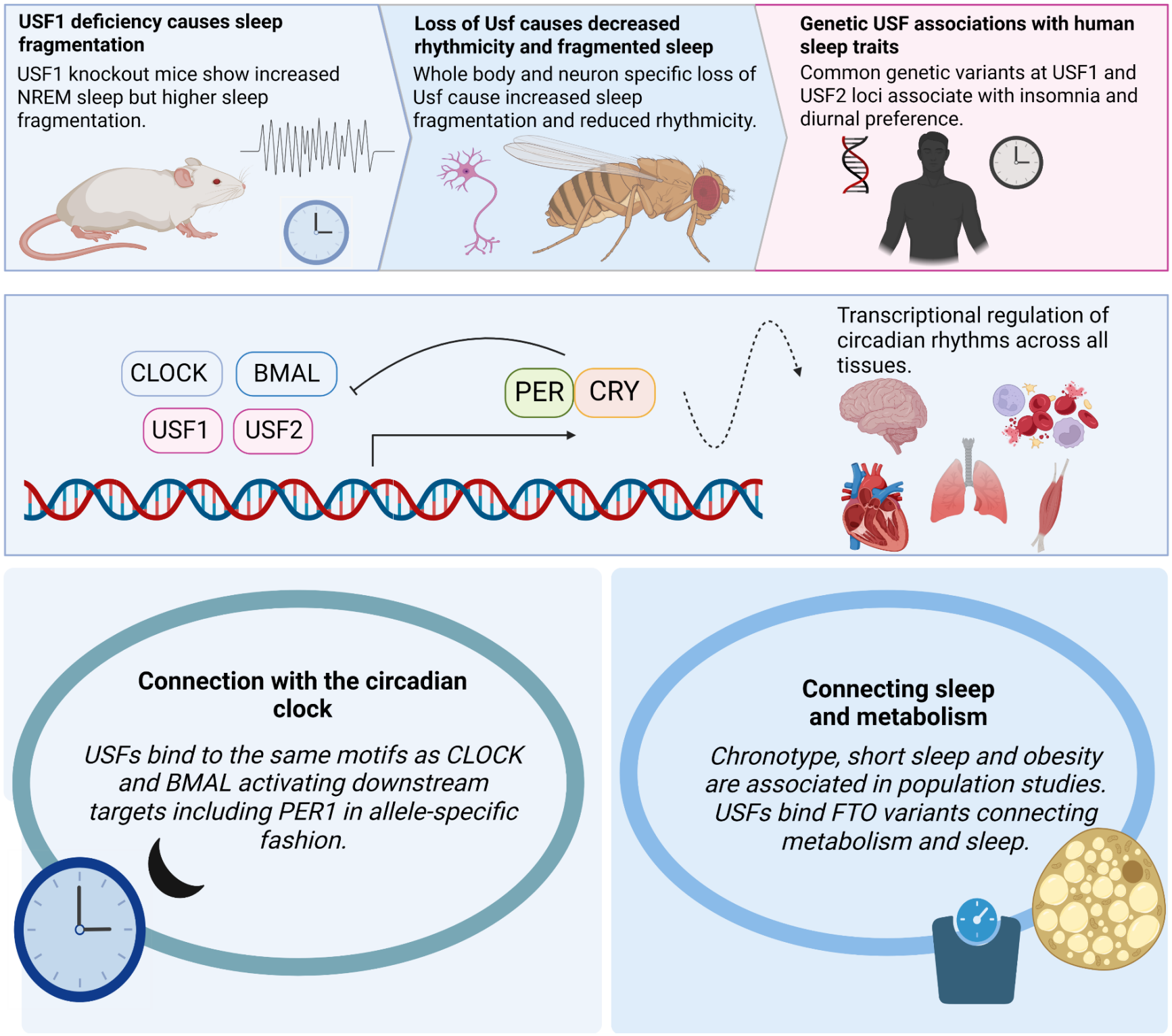
Study overview. Overview of pleiotropic roles of Upstream stimulatory factors (USFs) in regulating sleep, circadian rhythms and metabolism. We combine findings from humans, flies and mice where we assess phenotypic associations with objective sleep measures (EEG and activity tracking), biomarkers and blood cell counts. In addition, we explore sleep and metabolic associations in FinnGen, UK Biobank and other large human population cohorts. Finally, we explore effects of USF transcription factor binding, including on tissue specific and circadian gene expression.

**Fig. 2:**
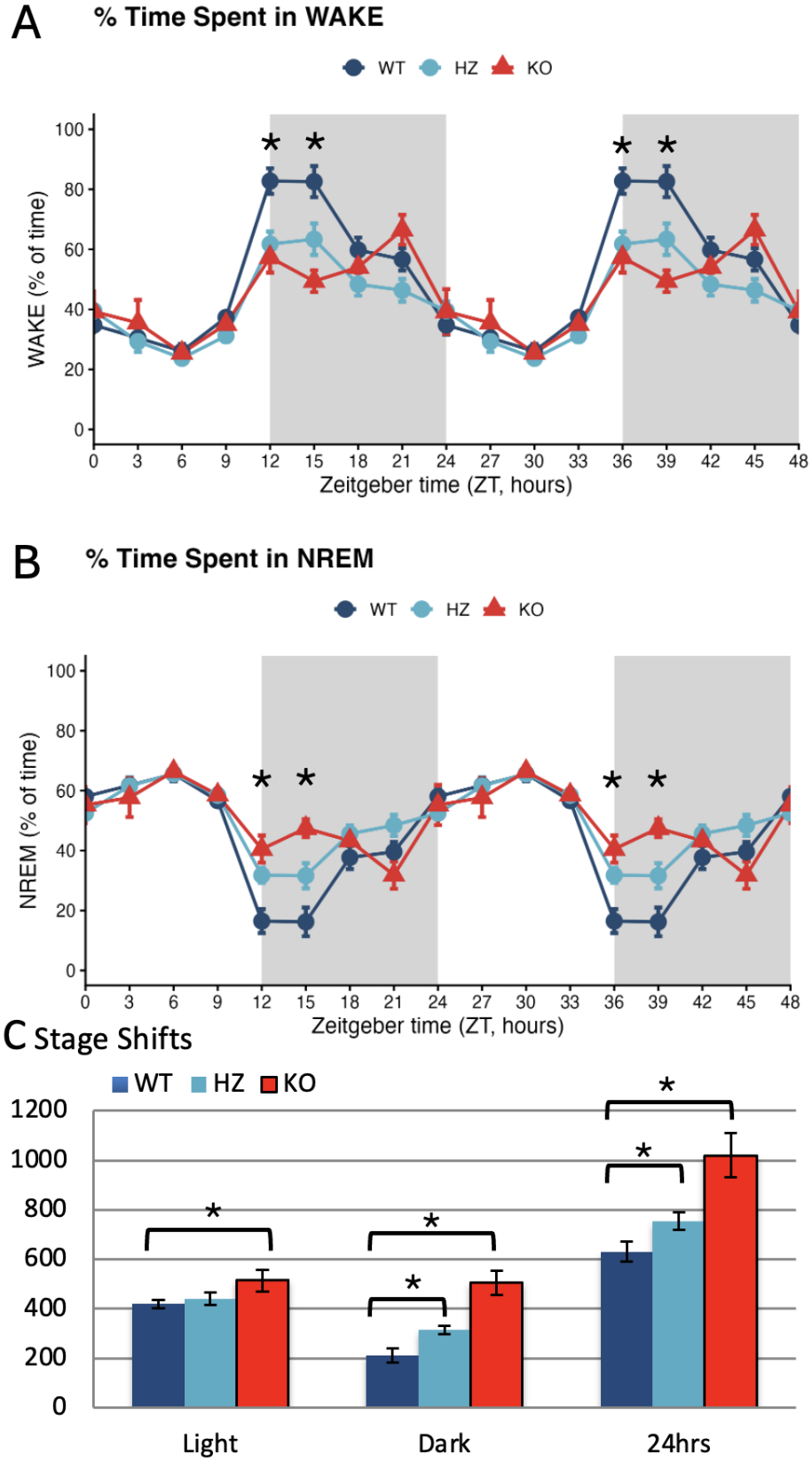
Systemic Usf1 deficiency results in change in sleep architecture in mice. **a)** Twenty-four-hour sleep–wake profiles showing the percentage of time spent in NREM sleep (WT vs KO, P < 0.05, Holm-Sidak) (**b**) and in wakefulness (WT vs KO, P < 0.05, Holm-Sidak) (**c**). Vigilance state transitions. Usf1^−/−^ mice exhibit a significantly higher frequency of stage shifts (WT vs KO and WT vs HZ, P < 0.05), indicating an inability to maintain consolidated sleep. Gray areas depict lights on/off. Data are presented as mean ± SEM. Days are double plotted for visualization. WT wild type (n = 8), HZ heterozygous knockout (n = 8), KO homozygous knockout (n = 4).

Overall increases in sleep duration can arise from multiple compensatory mechanisms following periods of degraded sleep architecture or elevated fragmentation. *Usf1*⁻*^/^*⁻ mice exhibited increased transitions between vigilance states (**Fig. 2c**), indicating sleep fragmentation and an inability to consolidate sleep. In addition, *Usf1*⁻*^/^*⁻ animals showed reduced tolerance to prolonged wakefulness during sleep deprivation (**Fig. S2**), suggesting increased sleep pressure despite longer NREM sleep duration.

### *Usf* disruption in *Drosophila melanogaster* results in decreased rhythmicity and fragmented sleep

We next investigated the role of USF in sleep and circadian regulation using whole body and neuron-specific perturbation of USF expression in *Drosophila melanogaster*. *Drosophila* have a single gene family member, *Usf,* with shared orthology to both human *USF1* (DIOPT weighted score: 7.84) and *USF2* (DIOPT weighted score: 6.83)(*14*).

We assessed parameters of sleep and circadian function in the *P{EP}Usf^G717^* mutant fly line, which carries an EP-element insertion at the *Usf* locus, and neuron-specific RNAi-mediated knockdowns (*nSyb-Gal4*>*Usf* RNAi). First, disruption of *Usf* transcript levels were confirmed by RT-qPCR in heads of mutant and knockdown models (**Fig. S3**). When shifted to constant darkness, both *Usf^G717^* and neuron-specific *Usf* knockdown flies exhibited decreased rhythmicity compared to controls (**Fig. 3a-e**, **Fig. S3a**). Although total sleep levels were unchanged between flies with disrupted *Usf* expression and controls, analysis of time spent in each *Drosophila* behavioral sleep state (*15*) revealed that *Usf^G717^* and neuron-specific *Usf* knockdowns experienced significantly less time in the long sleep state and significantly more time in the short sleep state compared to their respective controls (**Fig. 3f-h**). In line with these findings, and the increased vigilance state transitions in mice, both *Usf^G717^* and neuron-specific *Usf* knockdowns had significantly more sleep bouts compared to controls (**Fig.3i**) with the average sleep bout length being significantly shorter in both models of *Usf* disruption, indicating increased sleep fragmentation (**Fig. 3j**). *Usf^G717^* flies also experienced increased sleep discontinuity and spent more time awake after the first sleep onset of the dark period compared to controls (**Fig. 3k,l**), suggesting additional sleep maintenance deficits. Both *Usf^G717^* and neuron-specific *Usf* knockdowns had significantly reduced sleep latency (**Fig. 3m**), suggesting increased sleep pressure after the prolonged active period centered around the lights-off transition, even though total sleep levels remain unchanged. In line with this data, and the data suggesting increased sleep pressure in mice, both models of *Usf* disruption demonstrated increased P(doze) (**Fig. S3d**), a measure of sleep pressure in *Drosophila* (*16*). These findings indicate that *Usf* contributes to circadian rhythmicity through a role in the central nervous system, while some aspects of sleep maintenance observed in the whole-organism mutant suggest additional systemic pleiotropic effects.

**Fig. 3:**
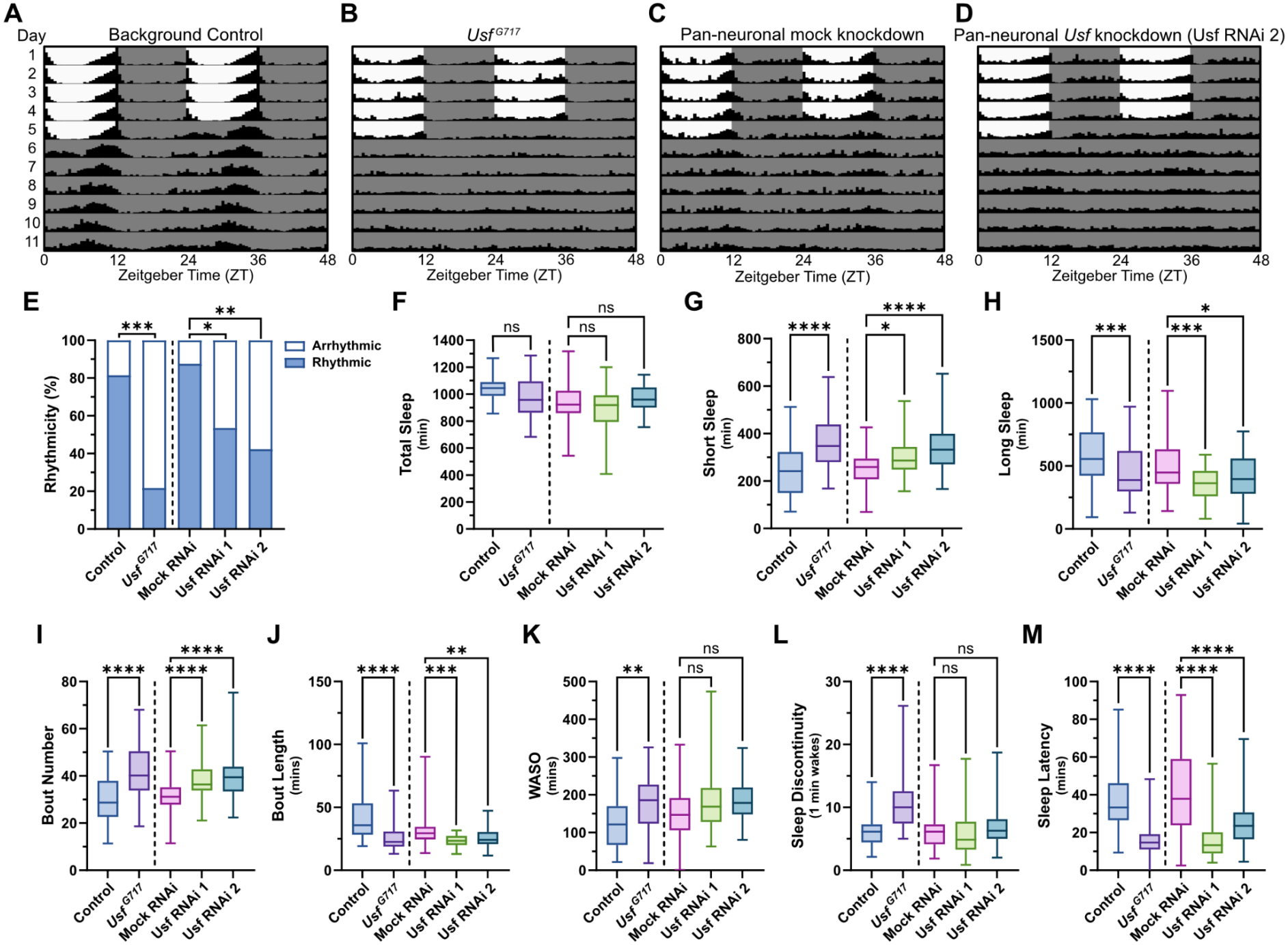
**Usf deficiency in Drosophila results in reduced rhythmicity, sleep fragmentation, and decreased sleep latency. a-d**, Representative double-plotted averaged actograms of locomotor activity from single replicates of control (**a**,**c**) and Usf disrupted flies (**b**,**d**) under 12-h light/12-h dark (LD) cycle followed by constant darkness (DD). Dark periods are indicated by gray shading of the actogram. **e**, Quantification of rhythmicity versus arrhythmic behavior for individually housed flies under constant dark conditions indicated reduced rhythmicity when Usf is disrupted. Statistical significance was determined by Fisher’s Exact test corrected for multiple testing. **f**-**h**, Quantification of sleep quantity parameters obtained from activity monitoring under LD conditions. Although no change is seen in total daily sleep (**f**), Usf disrupted flies spend more time in the short sleep state (**g**) and less time in the long sleep state (**h**). **i**-**l**, Quantification of sleep architecture from activity monitoring under LD conditions. Usf disrupted flies have more (**i**) bouts that are on average shorter in length (**j**). Whole-body mutants demonstrate additional deficits in sleep maintenance characterized by increased wake after the first sleep onset following lights off (**k**) and increased sleep discontinuity (**l**). **m**, Quantification of sleep latency for the first sleep bout of the dark period of LD conditions. Usf disrupted flies exhibit decreased sleep latency, suggesting elevated sleep pressure. **e-m**, Statistical significance was determined by one-way ANOVA followed by Šidák’s post hoc test. Adjusted p-values from the Šídák’s multiple comparisons test are indicated with asterisks. Box plots represent the median (center line), upper and lower quartiles (box limits), and range (whiskers). For Fisher’s exact and Šidák’s post hoc tests, ns = not significant at P = 0.05, * = significant at P < 0.05, ** = significant at P < 0.01, *** = significant at P < 0.001, **** = significant at P < 0.0001. n = 20 per genotype.

#### USF transcription factors are associated with sleep traits in humans

Circadian control is directed through peripheral tissues through a complex series of transcriptional regulators with tight feedback and timing of expression (**Fig. 4a**). To examine whether USFs function as transcriptional regulators of sleep and circadian rhythms across tissues, we first examined tissue-specific gene expression using data from earlier studies in mice and humans (*17*) including a recent analysis of rhythmic (circadian) eQTLs (*18*).

**Fig. 4:**
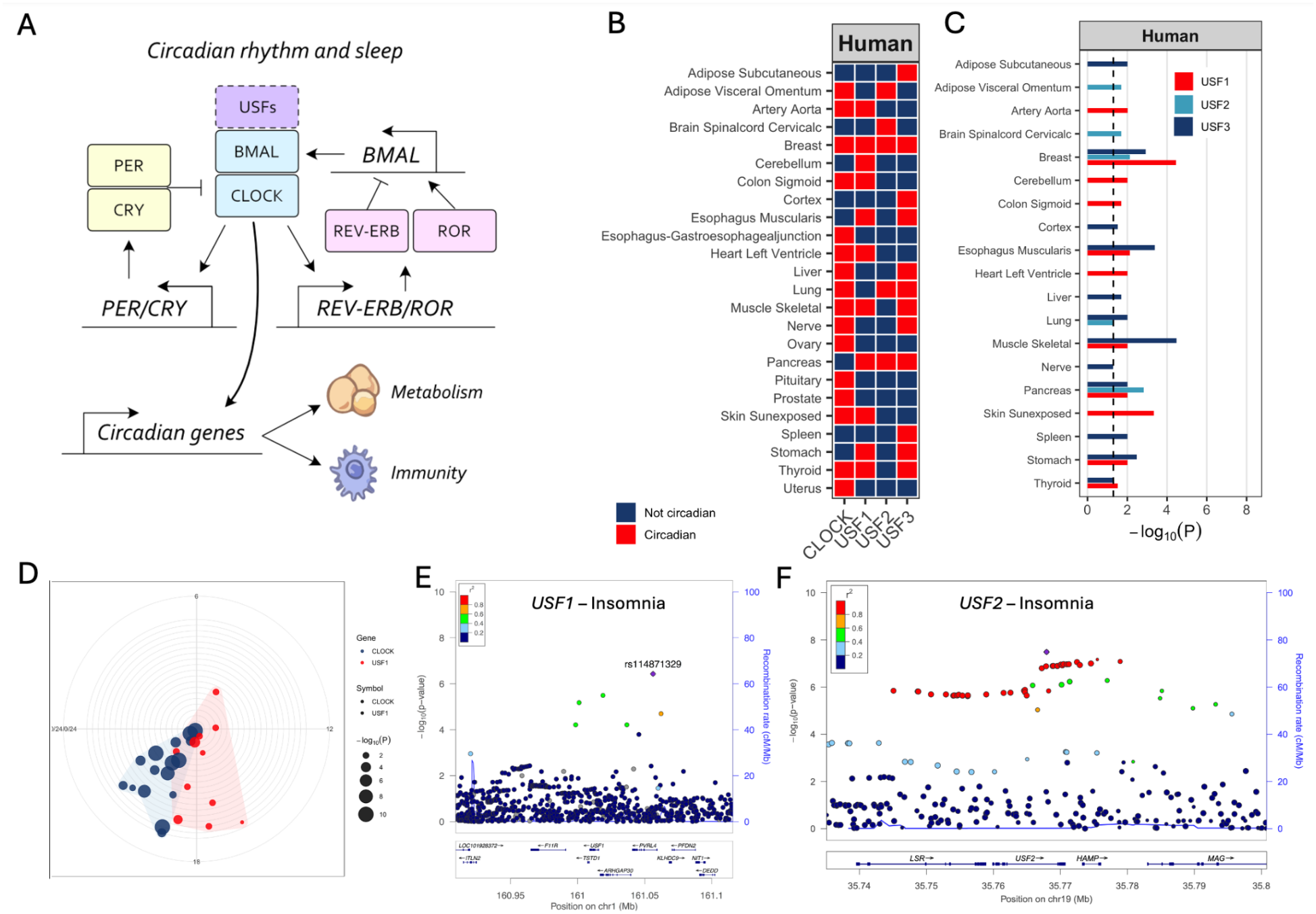
USF transcription factors display distinct circadian phase and amplitude characteristics across human tissues. a, Overview of how circadian rhythm is enacted across tissues through the core regulator families CLOCK, BMAL1, PER and CRY. **b** USFs have significant circadian rhythm across several human tissues. **c**. USF cosinor P-values per tissue. **d.** Relative phase of USF1 and CLOCK expression across human tissues. Data from GTEx and from curated circadian data through Rhino project (17) **e**-f USF1 and USF2 loci associate with insomnia. Data from UK Biobank (**e**) and from 23andMe (**f**), respectively.

We observed significant rhythmicity of *USF* transcripts across 19 tissues in humans, with specific circadian expression of *USF1*, *USF2*, and *USF3* in metabolically active tissues including pancreas (*USF1, USF2* and *USF3*), skeletal muscle (*USF1* and *USF3*), and liver (*USF3*) (**Fig. 4b,c**). Additionally, previous studies suggest a rhythmic cisQTL in the liver for *USF3* gene expression (*18*). Moreover, the peak expression time (acrophase) of *USF1* expression recapitulated the relative phase compared to *CLOCK*, *BMAL1*, *PER* and *CRY* transcripts, with *USF1* expression between the circadian activator and repressor peaks and prior to *CLOCK* expression across tissues (**Fig. 4d, Fig. S4-5**).

While most human tissues show evidence of circadian gene expression across multiple tissues (*17*), we next sought to evaluate the conservation of this association across species. The multispecies Rhino database (*17*) further revealed circadian expression of *Usf1* and *Usf2* in the suprachiasmatic nucleus in mice (*Usf1*, amplitude = 0.26, phase = 8h, P = 0.002; *Usf2*, amplitude = 0.36, phase = 8h, P = 0.02).

Motivated by this evidence in sleep and circadian rhythms, we investigated the contribution of common genetic variation at *USF* loci to sleep traits in the UK Biobank and earlier GWAS on sleep traits (*7*, *19*, *20*). Consistent with the sleep effects observed in model organisms, we observed that genetic variation at the *USF1* (rs114871329, beta = 0.071, P = 3*10^-7^, **Fig. 4e**) and *USF2* (rs10421599, beta = 0.0077, P = 5*10^-8^, **Fig. 4f)** loci were associated with self-reported insomnia symptoms. Further, the insomnia-associated variant at *USF2* is also associated with sleep medication use in FinnGen (rs10421599, OR **=** 0.98, P = 1.01*10^-5^). eQTL analyses in neuronal tissues show that rs10421599 is in perfect linkage disequilibrium with the lead eQTL for *USF2* expression in the brain (rs12973672; r² = 1; P = 4.6 × 10⁻¹²) (*21*). This finding supports a direct link between the insomnia-associated variant and altered *USF2* expression in the brain.

### USF1 and USF2 binding sites are enriched in sleep traits

As variants at *USF* loci are associated with insomnia, we hypothesized that *USF1* and *USF2* binding may play a broader regulatory role in sleep traits at the genome-wide level, and that their binding sites may be enriched for genetic signals related to sleep and circadian phenotypes. To test this, we analyzed GWAS data for sleep traits in the UK Biobank and integrated these results with ChIP-seq data for *USF1* and *USF2* from the ENCODE project. Analysis of ChIP-seq data reveals significant enrichment of USF binding sites for insomnia (*P*=2.1*10^-5^) and chronotype (*P*=6.8*10^-5^), with enrichment increasing in proximity to the binding peak (variants within 500 bp) (**Fig. S6**). At specific loci, *USF* binding overlapped canonical circadian genes. At the *PER1* locus, variants associated with chronotype and sleep duration localized to *USF* binding sites or were in linkage disequilibrium with variants within *USF1* and *USF2* binding regions (**Fig. 5a-b**). Notably, *USF* binding at this locus was allele-specific in heterozygous cell lines (**Fig. 5c**).

**Fig. 5:**
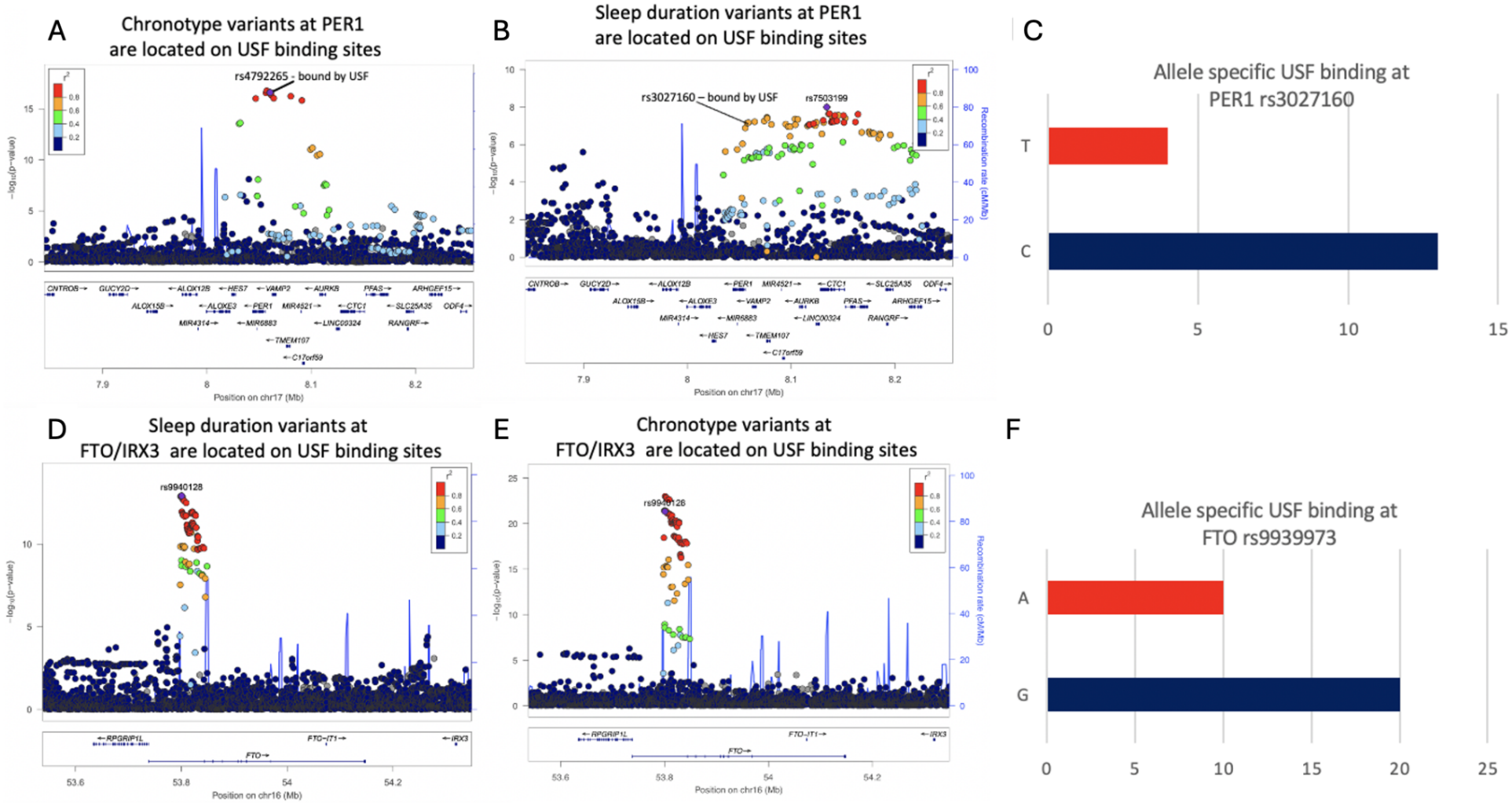
USF1 and USF2 binding sites are enriched in sleep traits including near master regulators for sleep and metabolism. **a**, **b**, Regional association plots at PER1 locus support a role of USF binding sites in genetic associations with chronotype (rs4792265) and sleep duration (rs3027160, in the promoter of PER1). **c**, Allele-specific binding of USF1 at the PER1 promoter (rs3027160) in heterozygous cell lines from ENCODE. Genetic variants at the PER1 locus associated with chronotype and sleep duration are located within USF binding peaks, demonstrating allele-specific occupancy that modulates circadian gene expression. **d**–**f**, Allele-specific binding of USF1 and USF2 at the FTO locus. Variants at the FTO locus (rs9940128, overlapping rs9939973, r^2^ = 1), which associate with both sleep duration (**d**) and chronotype (**e**), show allele specific binding of USFs across heterozygous ENCODE cell types, suggesting that USF binding may link sleep- and metabolism-associated regulatory variation at this locus (**f; Methods**).

Earlier GWAS have shown that a subset of loci associated with sleep duration, circadian rhythms and insomnia are also associated with metabolic and cardiovascular traits (*20*). For example, variants at the *FTO* (fat mass and obesity associated) locus are associated both with chronotype (*8*) and sleep duration (*22*). In our analysis, we saw that variants at the *FTO* locus were also bound by *USF1* and *USF2* in an allele-specific manner, suggesting that USFs may act at the intersection of sleep and metabolic traits (**Fig. 5d–f**).

## Discussion

Here we show that USFs coordinate sleep across three model organisms. Our study identifies Upstream Stimulatory Factors (USFs) as conserved regulators of circadian rhythms that connect sleep and metabolism through downstream effects on trait-associated regulatory programs. By integrating experimental evidence from mice and *Drosophila* with human transcriptomic, genetic, and functional genomic analyses, we demonstrate that USFs influence circadian rhythmicity, sleep fragmentation, and the shared genetic architecture of sleep-related traits. These findings extend current models of circadian regulation beyond canonical clock components and suggest that USFs can further contribute to organism-wide physiological homeostasis.

A central finding of this work is that disruption of USF function impairs circadian rhythmicity and sleep stability across species. *Usf1*-deficient mice exhibited reduced circadian amplitude, increased NREM sleep, reduced wakefulness, and marked sleep fragmentation. Similarly, *Drosophila* with whole-body or neuronal disruption of *Usf* displayed reduced rhythmicity and fragmented sleep architecture. These observations are consistent with earlier work demonstrating that USF1 can rescue CLOCK mutant phenotypes and that USF binding motifs overlap with those of CLOCK (*6*). Together, our findings support a model in which USFs function as components of a broader transcriptional regulatory network that contributes to the maintenance of stable circadian rhythms.

The *Drosophila* experiments further provide insight into the tissue-specific basis of these phenotypes. Neuron-specific knockdown of *Usf* was sufficient to reduce rhythmicity and alter sleep architecture, demonstrating a direct neuronal role in circadian regulation. In contrast, whole-body *Usf* disruption further altered sleep maintenance. These findings suggest that some consequences of USF deficiency arise through direct effects on central circadian and sleep regulation, whereas others reflect broader systemic effects. This distinction is important because it supports a model in which circadian phenotypes arise from both tissue-autonomous mechanisms and organism-wide physiological pathways.

Our analyses using data from humans provide independent support for the role of USFs in sleep and circadian biology. We observed rhythmic expression of USF family members across multiple human tissues and found that their phase relationships were highly coordinated with canonical clock genes. In addition, common genetic variants at *USF1* and *USF2* associated with insomnia. The observation that the lead insomnia-associated *USF2* variant is in strong linkage disequilibrium with a brain eQTL affecting *USF2* expression further supports a direct contribution of USF-mediated transcriptional regulation to human sleep physiology. Together, these findings demonstrate that the role of USFs in sleep regulation extends from model organisms to human populations.

Perhaps the most important implication of our findings is that USFs appear to operate at the intersection of sleep and metabolic pathways. Earlier work established roles for *USF1* in lipid metabolism, adiposity, and mitochondrial function (*5*). Concordantly, epidemiological studies have repeatedly linked circadian disruption and poor sleep to cardiometabolic and inflammatory diseases (*23*, *24*). Additionally we show that USF1 and USF2 binding sites are enriched for genetic signals underlying sleep and circadian traits and demonstrate allele-specific binding at both the circadian *PER1* locus (*8*) and the metabolic *FTO* locus (*25*). These observations suggest that in addition to being tightly coupled to circadian rhythms, USFs likely coordinate multiple physiological systems through shared transcriptional programs and provide a mechanistic explanation for the pleiotropic relationships observed between sleep and metabolism.

Several limitations should be considered. The observed pleiotropic effects may arise through a combination of vertical pleiotropy, in which altered circadian regulation influences downstream metabolic and immune phenotypes, and horizontal pleiotropy, in which USFs exert independent effects across multiple tissues. Our analyses cannot fully distinguish between these mechanisms. Furthermore, the available transcription factor binding datasets were derived from a limited set of cell types and may not capture the temporal and tissue-specific regulatory dynamics that characterize circadian biology.

Future studies using tissue-specific mammalian models and time-resolved functional genomics will be necessary to define the direct targets and context-specific actions of USF transcription factors, as well as further understand the regulatory dynamics driving binding site competition between E-box family members.

In summary, USFs are conserved regulators of sleep and circadian rhythms in flies, mice and humans. Their binding sites are enriched for sleep and circadian heritability and exhibit allele-specific activity overlapping regulatory variants at both circadian (*PER1*) and metabolic (*FTO*) loci. These findings identify transcription factor-level regulation as one mechanism through which sleep, circadian rhythms and metabolism share a genetic architecture. Our results also position USFs as candidate links between circadian biology and complex human diseases. Overall, the findings suggest USF transcription factors as conserved regulators of sleep and circadian rhythmicity that modulate shared effects on metabolism.

## METHODS

### Mouse experimental procedures

All animal procedures were approved by the University of Helsinki Ethical Committee for Animal Experiments and by the Regional Committee of the State Provincial Office and performed according to applicable national and regulatory standards established by the Directive 2010/63/EU of the European Parliament and the Council. Three groups of male C57BL/6J mice (wild type, WT; heterozygous Usf1 knockout, HZ; and homozygous Usf1 knockout, KO), aged three months at the time of surgery, were studied. The mice were housed on a 12 hour light/dark cycle (lights on at 8:30 am) at constant temperature (+22 ± 1 °C). Animals were provided with food and water *ad libitum*, and habituated to handling at least a week prior to surgery.

Mice went under general anesthesia (1 mg/mL , i.p., medetomidine; 50 mg/mL, i.p., ketamine; adjusted to weights) and were placed in a stereotaxic instrument (Kopf Instruments). During surgeries, animals were implanted with chronic epidural EEG and dorsal nuchal electromyogram (EMG) 0.075mm silver wire electrodes (California Fine Wire Co., USA) to study EEG activity and vigilance states. The EEG electrodes were placed bilaterally and frontoparietally to the skull (right and left hemispheres) using miniature gold-coated dental screws. The electrode connector was fixed to the skull using dental cement. Lidocaine (s.c., 10 mg/mL, adjusted for weights) was used to provide pain relief during surgery, and atipamezol (s.c., 5 mg/mL, adjusted for weights) was used to help the animal come out of anesthesia after the operation.

After surgery, mice were single-housed in plexiglass cages and allowed to recover for up to three weeks before being connected to flexible counterbalanced cables for EEG/EMG recording. Mice were habituated to the recording cables for two weeks before baseline recordings were started. Experiments we done in group of wild type (N=9), heterozygous knockout (N = 8), homozygous knockout (N = 4), and replicated in wild type (N=9), heterozygous knockout (N = 8), homozygous knockout (N = 4) animals.

#### EEG/EMG recording

Continuous recordings were collected throughout all experiments. EEG and EMG signals were amplified (gain 10K and 5K respectively), filtered (high pass: 0.2 Hz; low pass 100 Hz), sampled at 200 Hz, and recorded using Spike2 (Cambridge Electronic Devices).

#### Mouse sleep monitoring

To study sleep homeostasis, all mice were subjected to six hour sleep deprivations (SD). After baseline recordings of at least 48 hours, SD began at lights on (8:30) and lasted for six hours. Animals were kept awake by the introduction of novel objects (Franken et al, 1991). When an animal appeared to be sleepy, the cage was tapped and/or a new object was given to the animal. When the last hour of deprivation was over, animals were left undisturbed so that recovery sleep (RS) could be recorded and analyzed. EEG/EMG recordings were collected throughout the deprivation and during recovery sleep.

#### Scoring and analysis of vigilance states

Data was scored manually in four second epochs using the Spike2 sleep scoring script Sleepscore, version 1.01. Each 4s epoch was scored as WAKE, NREM or REM, based on standard criteria: WAKE as low-amplitude, high frequency EEG combined with EMG signal; NREM as high-amplitude EEG with slow delta oscillations (0.8-4 Hz) and a reduced EMG signal as compared to wake; and REM as low-amplitude, high-frequency EEG with presence of theta (5-9 Hz) and a flat EMG. Artifacts were marked if they appeared in both EEG and EMG. The percentage of time spent in each vigilance state was then calculated in 3 hour time bins for the 24 hour baseline data and in 1 hour time bins for SD/RS data. Additionally, the total number of vigilance state transitions (i.e., changes from one vigilance state to another) was calculated per 24 hours as well as separately for the 12-hour light period and the 12-hour dark cycle period for the baseline data.

#### Statistical analysis

SigmaStat 3.1 was used for analyses of vigilance states, state transitions and sleep deprivation. We used Two-Way Repeated Measures ANOVA with Holm-Sidak post-hoc tests to compare data across genotypes (WT, HZ, KO) for sleep stages, vigilance stage transitions, and the number of interventions during sleep deprivation. Circadian rhythm analysis was performed from hourly EEG-derived wakefulness, NREM, and REM sleep measures that were averaged across multiple recording days for each animal to generate representative 24-hour sleep–wake profiles under light–dark conditions. A single-component 24-hour cosinor model was fitted separately to each animal to estimate the mesor, amplitude, and acrophase. Genotype differences in amplitude and mesor were evaluated using one-way ANOVA followed by Tukey’s post hoc tests. Acrophase differences were assessed using Watson–Williams circular ANOVA, with Holm correction for pairwise comparisons, and statistical significance was defined as P < 0.05. Analyses were performed in R version 4.6.2.

### Drosophila Husbandry

All *Drosophila* lines used in this study were raised on standard cornmeal/agar medium. Flies were reared under a 12-hour light/12-hour dark cycle at 25°C with a relative humidity ranging between 50-70%. *Drosophila* strains used in this study include OregonR-P2 (Oregon R, Bloomington *Drosophila* Stock Center BDSC: 2376; referred to as background control or control), nSyb-Gal4 (BDSC: 51635), P{EP}Usf^G717^ (BDSC: 33460), UAS-GFP RNAi (BDSC:41553; referred to as mock knockdown or Mock RNAi), Usf^JF02004^ (BDSC:25982; referred to as Usf RNAi 1), and Usf^GD4094^ (Vienna Drosophila Resource Center VDRC: 43935; referred to as Usf RNAi 2).

#### *Drosophila* Reverse Transcription Quantitative PCR (RT-qPCR)

For each genotype, heads from 20 male flies per genotype were used for RNA extraction. Heads were crushed in TRIzol reagent (Invitrogen). Extracted RNA was pelleted, resuspended in RNase-free water and treated with DNA-free DNA Removal Kit before cDNA library construction using the ProtoScript II kit (NEB). qPCR replicates were carried out using FastStart universal SYBR Green Master (Rox) and a LightCycler 480 (Roche). Relative expression was determined by ΔΔC_T_ method with normalization to Rp49 expression. Primers used were *Usf* forward 5’-GCAGGGCGAGATTGACAC-3’, *Usf* reverse 5’-TTCAGGCGATCAAGTTCCTC-3’, *Rp49* forward 5’-ATGCTAAGCTGTCGCACAAATG −3’, and *Rp49* reverse 5’-GTTCGATCCGTAACCGATGT −3’. Technical replicates were run in triplicate for each cDNA sample for both *Usf* and *Rp49*.

### *Drosophila* sleep and behavioral rhythm monitoring

*Drosophila* locomotor activity was collected by infrared beam break quantification using the *Drosophila* Activity Monitors system (DAM2 model) by TriKinetics Inc (Waltham MA). Individual 3-8-day-old male flies were loaded into glass tubes containing standard fly food. Flies were allowed to acclimate to monitoring conditions, 25°C with a relative humidity ranging between 50-70% and the incubator light source, for at least three days before measures were used for behavioral analysis. Data was collected for behavioral analysis for seven days under 12-hour/12-hour light/dark conditions and an additional 6 days under constant darkness. Data was analyzed in ClockLab and RStudio. Sleep was defined as any period absent of beam breaks lasting 5 minutes or longer, as previously described(*26*, *27*). In-depth analysis of recently described(*15*) behaviorally defined sleep states was assessed with short sleep states encompassing any sleep bout lasting greater than 5 but shorter than 30 minutes, intermediate sleep states encompassing any bout lasting longer than 30 minutes but shorter than 60 minutes, and long sleep states encompassing any bout lasting 60 minutes or longer. Wake after sleep onset (WASO) was defined as the cumulative minutes of wake after the first sleep bout of the dark period of the LD regimen. Sleep discontinuity was defined as the number of one-minute wakes(*28*), representing the smallest possible wake window between sleep bouts. Sleep latency was defined as the amount of time between lights-off and initiation of the first nighttime sleep bout during the LD regimen. P(Doze) and P(Wake) were calculated as previously described (PMID: 32303656), with P(Doze) representing the rate, or probability, of active bins of activity monitoring transitioning to an inactive bin in the subsequent minute and P(wake) representing the rate, or probability, of inactive bins of activity monitoring transitioning to an active bin in the subsequent minute. Data from the constant darkness portion of the activity monitoring was used to determine the presence of rhythmic behavior. Rhythmicity was scored as previously described(*29*) with some modifications. For behavior to be scored as rhythmic two criteria had to be met. First, a peak of activity centered near ZT24 must be present with 95% confidence using Χ^2^ analysis of the periodogram. Second, the strength of rhythmic behavior must exceed a maximum amplitude greater than 0.003. For all measures, at least two biological replicates were performed with a total of at least 20 flies surviving the full monitoring period. If flies survived the LD regimen but died during the constant darkness phase, those flies were only included in the analysis of LD parameters.

#### Circadian Gene Expression and eQTL Analysis

Gene Expression Rhythmicity: Transcriptomic data was utilized to evaluate the circadian expression of USF1, USF2, and USF3 transcripts and canonical core clock genes across human tissues using data from earlier studies as implemented in Rhino(*17*) and rhythmic QTL data (*18*). In short these studies assessed the peak expression time (acrophase) of transcripts by computing a relative phase compared to canonical clock gene transcripts. Additionally, we compared the rhythms using data from GTEx v7(*30*) using time of death as a proxy for circadian phase and adjusting for ischemic time, age, sex and PEER factors. The rhythms were examined tissue wide including metabolically active tissues like the pancreas, liver, and skeletal muscle. We applied cosinor analysis to generate P-values assessing rhythmicity using R version 4.6.0 (2026-04-24).

Expression quantitative trait loci (eQTL) data from neuronal tissues was evaluated to identify regulatory variants for *USF* expression in the brain using the FIVEx resource.(*31*) Linkage disequilibrium (LD) was calculated (r² value) to test the relationship between the lead eQTL for *USF2* expression (rs12973672) and insomnia-associated variants.

#### Transcription factor binding enrichment and allele-specific binding

USF1 and USF2 ChIP-seq peaks were obtained from the ENCODE project. Enrichment of sleep and circadian GWAS signals within USF binding sites was tested across sleep traits using stratified LD score regression (*32*). Allele-specific binding was assessed in ENCODE cell lines heterozygous for the variant of interest by counting ChIP-seq reads carrying each allele and testing for allelic imbalance using ABC (*33*).

#### Cohorts and GWAS analyses

Genetic association analyses were performed using data from the UK Biobank, FinnGen, and earlier sleep trait GWAS available from the Sleep disorder knowledge portal, and in studies available at the GWAS catalog. Additionally, we obtained summary statistics for insomnia from 23andMe Research Institute.

FinnGen (https://www.finngen.fi/en) is a large project that started in August 2017 and aims to accumulate longitudinal data from genetic assays and electronic health records of 500,000 Finnish biobank participants. Participants in the FinnGen study provided their informed consent in accordance with the Finnish Biobank Act. The project also utilizes data from the nationwide health register (established in 1969) and older research cohorts, which were transferred to Finnish biobanks after National Supervisory Authority for Welfare and Health (Fimea) approval. The Coordinating Ethics Committee of the Hospital District of Helsinki and Uusimaa (HUS) approved the FinnGen study protocol HUS/990/2017. The samples were genotyped with ThermoFisher Axiom custom array v2, and genotypes were imputed via a Finnish-specific WGS reference panel (N ≈ 9000)(*34*).

Specifically, Kurki et al.(*34*) defined a set of individuals of Finnish genetic ancestry, by performing a PCA using a subset of variants with a high-quality genotype probability and low missingness. These genotypes met the following criteria: an IMPUTE2 genotype information score ≥0.95, missingness ≤0.01 (i.e.,according to genotype probability) and MAF ≥0.05. Association analyses were performed using the LMM method in Regenie(*35*) adjusting for age, sex, principal components, genotyping platform, and study specific additional covariates. For FinnGen contributors please see **Supplementary Table 1**.

The UKBB (www.ukbiobank.ac.uk) database has prospective genetic and medical data from 500,000 UK participants aged between 40 and 69 years(*36*). Patients and controls consented to the regular collection of blood, urine, and saliva samples, as well as the provision of health-related lifestyle information. Sample collection, storage, and hematological assays were unified and quality-checked with the UKBB protocol. The data were requested from UKBB through Application 9072 and genetic association testing was done using regenie(*35*), adjusting for age, sex, assessment center and ten first principal components.

#### Ethics statements

##### FinnGen

Study subjects in FinnGen provided informed consent for biobank research, based on the Finnish Biobank Act. Alternatively, separate research cohorts, collected prior the Finnish Biobank Act came into effect (in September 2013) and start of FinnGen (August 2017), were collected based on study-specific consents and later transferred to the Finnish biobanks after approval by Fimea (Finnish Medicines Agency), the National Supervisory Authority for Welfare and Health. Recruitment protocols followed the biobank protocols approved by Fimea. The Coordinating Ethics Committee of the Hospital District of Helsinki and Uusimaa (HUS) statement number for the FinnGen study is Nr HUS/990/2017.

The FinnGen study is approved by Finnish Institute for Health and Welfare (permit numbers: THL/2031/6.02.00/2017, THL/1101/5.05.00/2017, THL/341/6.02.00/2018, THL/2222/6.02.00/2018, THL/283/6.02.00/2019, THL/1721/5.05.00/2019 and THL/1524/5.05.00/2020), Digital and population data service agency (permit numbers: VRK43431/2017-3, VRK/6909/2018-3, VRK/4415/2019-3), the Social Insurance Institution (permit numbers: KELA 58/522/2017, KELA 131/522/2018, KELA 70/522/2019, KELA 98/522/2019, KELA 134/522/2019, KELA 138/522/2019, KELA 2/522/2020, KELA 16/522/2020), Findata permit numbers THL/2364/14.02/2020, THL/4055/14.06.00/2020, THL/3433/14.06.00/2020, THL/4432/14.06/2020, THL/5189/14.06/2020, THL/5894/14.06.00/2020, THL/6619/14.06.00/2020, THL/209/14.06.00/2021, THL/688/14.06.00/2021, THL/1284/14.06.00/2021, THL/1965/14.06.00/2021, THL/5546/14.02.00/2020, THL/2658/14.06.00/2021, THL/4235/14.06.00/2021, THL/4990/14.02.00/2023 Statistics Finland (permit numbers: TK-53-1041-17 and TK/143/07.03.00/2020 (earlier TK-53-90-20) TK/1735/07.03.00/2021, TK/3112/07.03.00/2021) and Finnish Registry for Kidney Diseases permission/extract from the meeting minutes on 4th July 2019.

The Biobank Access Decisions for FinnGen samples and data utilized in FinnGen Data Freeze 13 include: THL Biobank BB2017_55, BB2017_111, BB2018_19, BB_2018_34, BB_2018_67, BB2018_71, BB2019_7, BB2019_8, BB2019_26, BB2020_1, BB2021_65, BB22-0025-A01, BB22-0025-A03, BB23-0222-A01, BB22-0025-A04, BB22-0025-A06, BB22-0025-A08, THLBB2024_30. Finnish Red Cross Blood Service Biobank 7.12.2017, 13.11.2023, 001-2023, Helsinki Biobank HUS/359/2017, HUS/248/2020, HUS/430/2021 §28, §29, HUS/150/2022 §12, §13, §14, §15, §16, §17, §18, §23, §58, §59, HUS/128/2023 §18, BB22-0025-A01, BB22-0025-A02, BB22-0025-A05, BB22-0025-A07, BB22-0025-A09, BB22-0025-A10, BB22-0025-A03, BB23-0222-A01, BB22-0025-A04, BB22-0025-A06, BB22-0025-A08, Amendment_BB22-0025-A05, Decision allowing to continue data processing until 31st Aug 2027: BB_2021-0140, HUS/150/2022 §12, BB_2021-0139, HUS/150/2022 §13, BB_2021-0161,HUS/150/2022 §14, BB_2021-0164, HUS/150/2022 §15, BB_2021-0169, HUS/150/2022 §16, BB_2021-0170, HUS/150/2022 §17, BB_2021-0179, HUS/150/2022 §18, BB_2022-0262, HUS/150/2022 §58, BB22-0067, HUS/150/2022 §59, Auria Biobank AB17-5154 and amendment #1 (August 17 2020) and amendments BB_2021-0140, BB_2021-0156 (August 26 2021, Feb 2 2022), BB_2021-0169, BB_2021-0179, BB_2021-0161, AB20-5926 and amendment #1 (April 23 2020) and it’s modifications (Sep 22 2021), BB_2022-0262, BB_2022-0256, BB22-0025-A01, BB22-0025-A02, BB22-0025-A03, BB23-0222_A01, BB22-0025-A02, BB22-0025-A05, BB22-0025-A07, BB22-0025-A09, BB22-0025-A10, BB22-0025-A03, BB23-0222-A01, BB22-0025-A04, BB22-0025-A06, BB22-0025-A08, Decision allowing to continue data processing until 31st Aug 2027: AB20-5926, BB_2021-0140, BB_2021-0156, BB_2021-0161, BB_2021-0161, BB_2021-0164, BB_2021-0169, BB_2021-0179, BB_2022-0262, Biobank Borealis of Northern Finland_2017_1013, 2021_5010, 2021_5010 Amendment, 2021_5018, 2021_5018 Amendment, 2021_5015, 2021_5015 Amendment, 2021_5015 Amendment_2, 2021_5023, 2021_5023 Amendment, 2021_5023 Amendment_2, 2021_5017, 2021_5017 Amendment, 2022_6001, 2022_6001 Amendment, 2022_6006 Amendment, 2022_6006 Amendment_2, BB22-0067, 2022_0262, 2022_0262 Amendment, BB22-0025-A01, BB22-0025-A02, BB22-0025-A05, BB22-0025-A07, BB22-0025-A09, BB22-0025-A10, BB22-0025-A03, BB23-0222-A01, BB22-0025-A04, BB22-0025-A06, BB22-0025-A08, Decision allowing to continue data processing until 31st Aug 2027: BB/2021/5015, BB/2021/5017, BB/2021/5018, BB/2021/5023, BB/2022/6006, BB/2022/6001, BB/2022-0262, BB/2021/5010, Biobank of Eastern Finland 1186/2018 and amendment 22§/2020, 53§/2021, 13§/2022, 14§/2022, 15§/2022, 27§/2022, 28§/2022, 29§/2022, 33§/2022, 35§/2022, 36§/2022, 37§/2022, 39§/2022, 7§/2023, 32§/2023, 33§/2023, 34§/2023, 35§/2023, 36§/2023, 37§/2023, 38§/2023, 39§/2023, 40§/2023, 41§/2023, BB22-0025-A01, BB22-0025-A02, BB22-0025-A05, BB22-0025-A07, BB22-0025-A09, BB22-0025-A10, BB22-0025-A03, BB23-0222-A01, BB22-0025-A04, BB22-0025-A06, BB22-0025-A08, Decision allowing to continue data processing until 31st Aug 2027: MO-BB_2021-0179-A0, MO-BB_2021-0156_PRE-A01, BB_2021-0140, MO-BB_2021-0170_PRE-A0, MO-BB_2021-0169-A01, MO-BB_2022-0256-A01, MO-BB_2021-0161-A01, MO-BB_2021-0161-A02, BB22-0067-A01, MO-BB_2022-0262-A0, Finnish Clinical Biobank Tampere MH0004 and amendments (21.02.2020 & 06.10.2020), BB2021-0140 8§/2021, 9§/2021, §9/2022, §10/2022, §12/2022, 13§/2022, §20/2022, §21/2022, §22/2022, §23/2022, 28§/2022, 29§/2022, 30§/2022, 31§/2022, 32§/2022, 38§/2022, 40§/2022, 42§/2022, 1§/2023, BB2021-0140, BB22-0025-A01, BB_2021-0161, BB22-0025-A02, BB22-0025-A05, BB22-0025-A07, BB22-0025-A09, BB22-0025-A10, BB22-0025-A03, BB23-0222-A01, BB22-0025-A04, BB22-0025-A06, BB22-0025-A08, Decision allowing to continue data processing until 31st Aug 2027: BB_2021-0140, BB_ 2021-0161, BB_ 2021-0179, BB_ 2021-0156, BB_ 2021-0169, BB_ 2021-0170, BB22-0067-A01, Central Finland Biobank 1-2017, BB_2021-0169, BB_2021-0179, BB_2022-0256, BB_2022-0262, Decision allowing to continue data processing until 31st Aug 2027 for projects: BB_2021-0179, BB22-0067,BB_2022-0262, BB_2021-0170, BB_2021-0164, BB_2021-0161, and BB_2021-0169, BB22-0025-A01, BB22-0025-A02, BB22-0025-A05, BB22-0025-A07, BB22-0025-A09, BB22-0025-A10, BB22-0025-A03, BB23-0222-A01, BB22-0025-A04, BB22-0025-A06, BB22-0025-A08, Terveystalo Biobank STB 2018001 and amendment 25th Aug 2020, Finnish Hematological Registry and Clinical Biobank decision 18th June 2021, Amendment 2nd January 2024 and Arctic biobank P0844: ARC_2021_1001, ARC_2023_3003 (BB22-0025-A01), BB22-0025-A03, BB23-0222-A01, BB22-0025-A04, BB22-0025-A06, BB22-0025-A08.

##### UK Biobank

The North West Multi-centre Research Ethics Committee (MREC) has granted the Research Tissue Bank (RTB) approval for the UKB that covers the collection and distribution of data and samples (http://www.ukbiobank.ac.uk/ethics/). Our work was performed under the UKB application number 9072. All participants included in the conducted analyses have given a written consent to participate.

##### VIsualization

The Figure 1 Graphical abstract was created by Ollila HM. Overview of USF transcription factors in pleiotropy between sleep, circadian rhythms and in immune and cardiometabolic traits. 2026. BioRender.

## Acknowledgements

We would like to thank the research participants and employees of 23andMe Research Institute and the various biobanks and cohorts analyzed for making this work possible.

## Funding

This work was supported by the Research Council of Finland (H.M.O); by NIH RM1HG010461, R01CA273198, and a Pew Biomedical Scholars grant to N.S.-A; and by NIH-NHLBI 1R01 HL146751-01A1 to R.S. and J.A.W.

## Notes

### Competing Interest Statement

The authors have declared no competing interest.

