## Supplementary Figures for "USF family transcription factors bridge sleep, metabolism and circadian rhythms across tissues"



**Fig S1. Amount of REM sleep in USF1-/- animals.** **2**

**Fig S2. Number of interventions during sleep deprivation** **3**

**Fig S3 qRT-PCR of Usf disruption in Drosophila mutant and neuronal knockdown models and supplementary sleep data.** **4**

**Fig S4. Relationship between peak expression times across selected circadian genes.** **5**

**Fig S5. Relative expression of USF2 and USF2 and CLOCK/BMAL and PER/CRY transcripts by time of death** **6**

**Fig S6. Enrichment of signal at USF binding sites across sleep traits** **7**

Fig S1. Amount of REM sleep in USF1-/- animals.

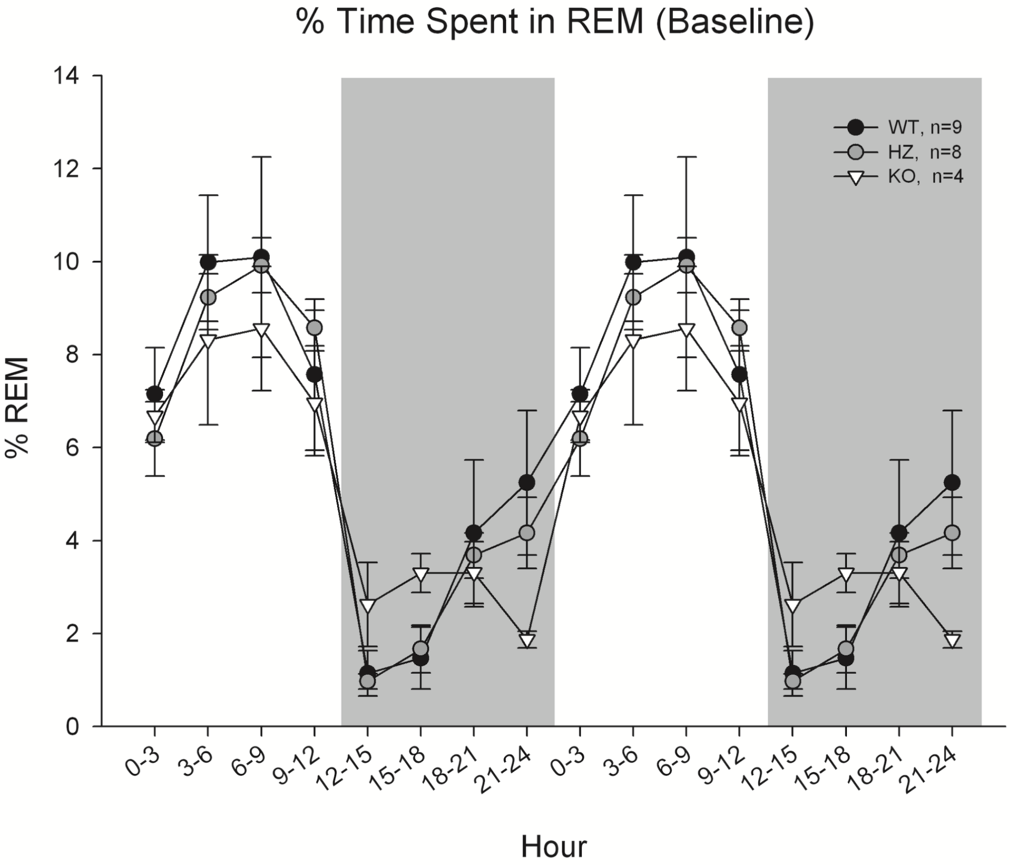



**Amount of REM sleep in USF1-/- animals.** Quantification of the amount of time spent in rapid eye movement (REM) sleep over 24 hours in wild-type control and *Usf1*−/− mice, determined by electroencephalography (EEG). Total REM sleep duration remains unchanged between genotypes. Statistical significance was determined using SigmaStat 3.1, ns = not significant at P 0.05.

### Fig S2. Number of intervenions during sleep deprivation

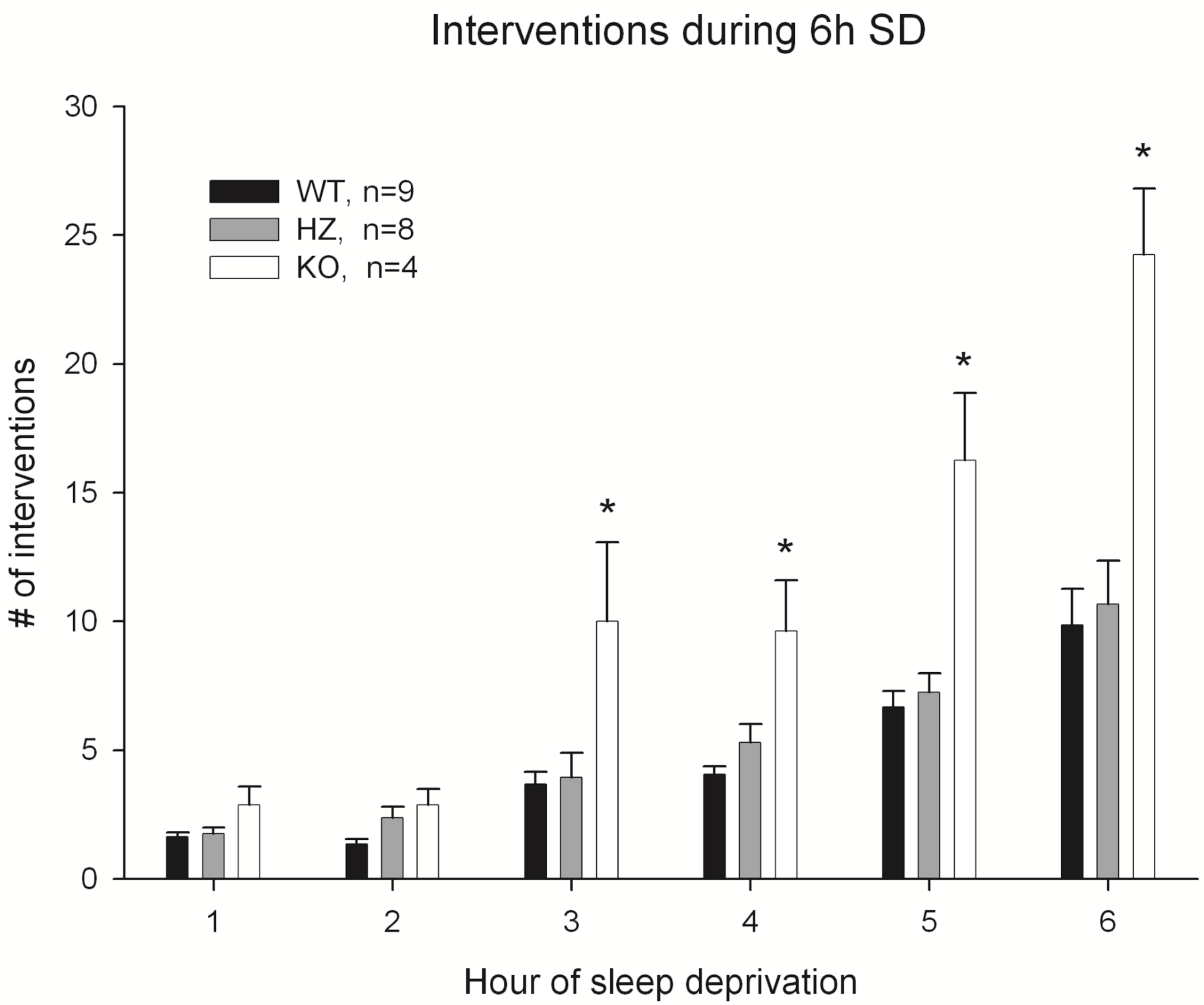



**Number of interventions during sleep deprivation (gentle handling)** Quantification of the number of interventions (such as introduction of novel objects) required to maintain wakefulness during a 6-hour sleep deprivation period. *Usf1*−/− animals exhibit reduced tolerance to prolonged wakefulness compared to wild-type controls, reflecting increased sleep pressure despite longer NREM sleep durations.

### Fig S3 qRT-PCR of Usf disruption in *Drosophila* mutant and neuronal knockdown models and supplementary sleep data.

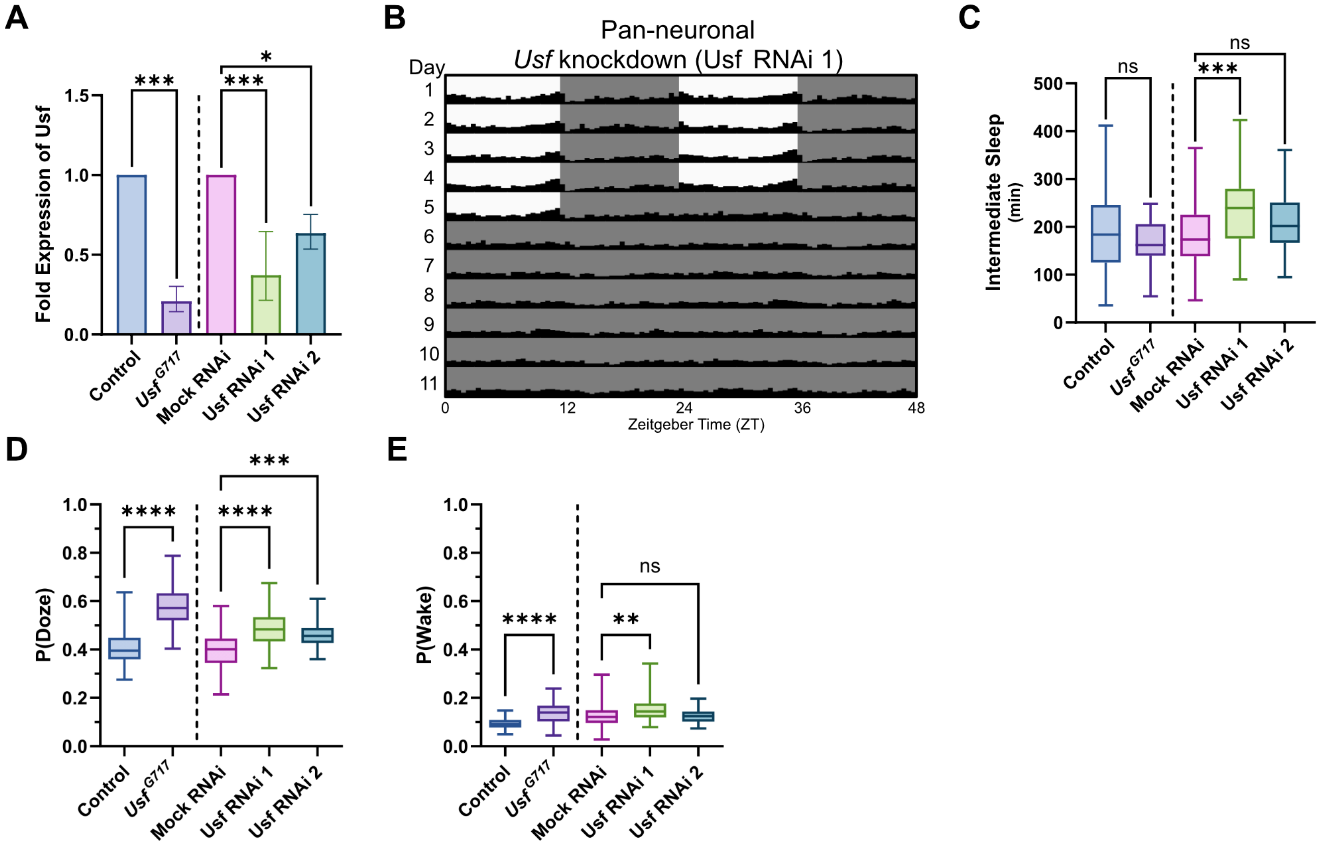



(**a**) Fold change in *Usf* expression from control and *Usf*-disrupted fly heads determined by RT-qPCR. Relative expression was determined by the $\Delta\Delta Ct$ method (**b**) Representative double-plotted averaged actograms of locomotor activity from a single replicate of *Usf* RNAi 1 (**c**) Quantification of time spent in the intermediate sleep state by control and *Usf*-disrupted flies. (**d**,**e**) Quantification of conditional (**d**) sleep, P(doze), and (**e**) wake, P(wake), probabilities of control and *Usf*-disrupted flies. Statistical significance was determined by one-way ANOVA followed by Šidák’s post hoc test. Adjusted p-values from the Šídák's multiple comparisons test are indicated with asterisks, ns = not significant at P 0.05, * = significant at $P < 0.05$,** = significant at $P < 0.01$, *** = significant at $P < 0.001$, *** = significant at $P < 0.0001$.

### Fig S4. Relationship between peak expression times across selected circadian genes.

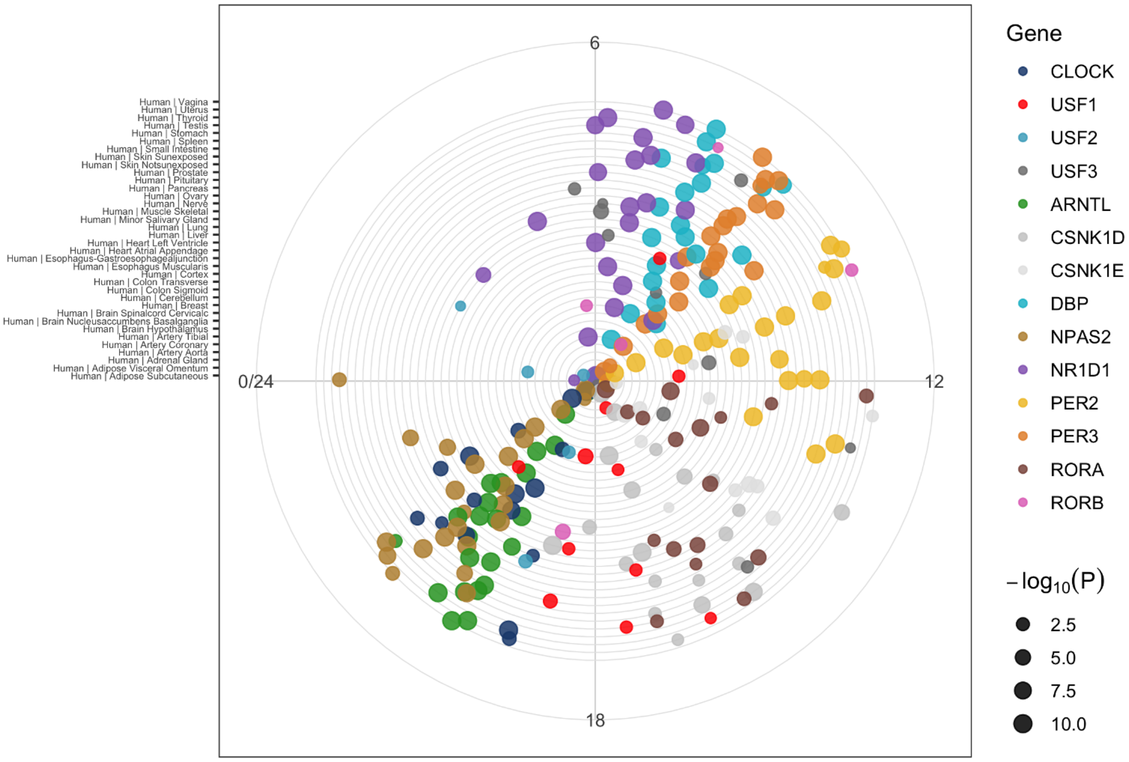


**Relationship between peak expression times across selected circadian genes.** Relative phase mapping of the peak expression time (acrophase) for *USF1* compared to canonical core clock gene transcripts (*CLOCK*, *BMAL1*, *PER*, and *CRY*) across human tissues using rhythmic data from GTEx obtained from Rhino portal.

Fig S5. Relative expression of USF2 and USF2 and CLOCK/BMAL and PER/CRY transcripts by time of death

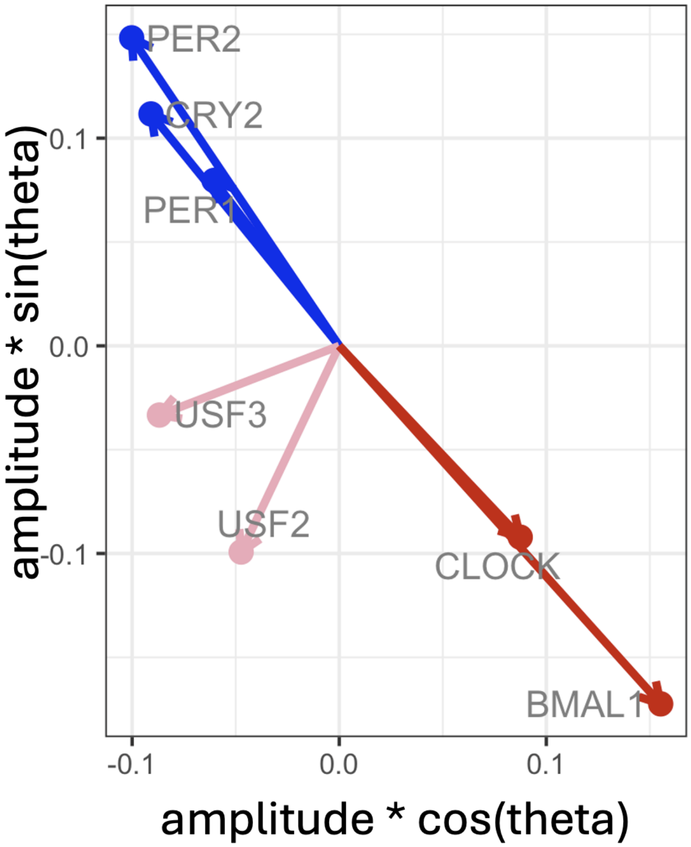


**Relative expression of USF2 and USF2 and CLOCK/BMAL and PER/CRY transcripts by time of death**. Rhythmic expression patterns of *USF2*, *CLOCK/BMAL*, and *PER/CRY* transcripts evaluated across human tissues according to time of death. Transcriptomic analyses were adjusted for ischemic time, age, sex, and peer factors in GTEx V7 data.

### Fig S6. Enrichment of signal at USF binding sites across sleep traits

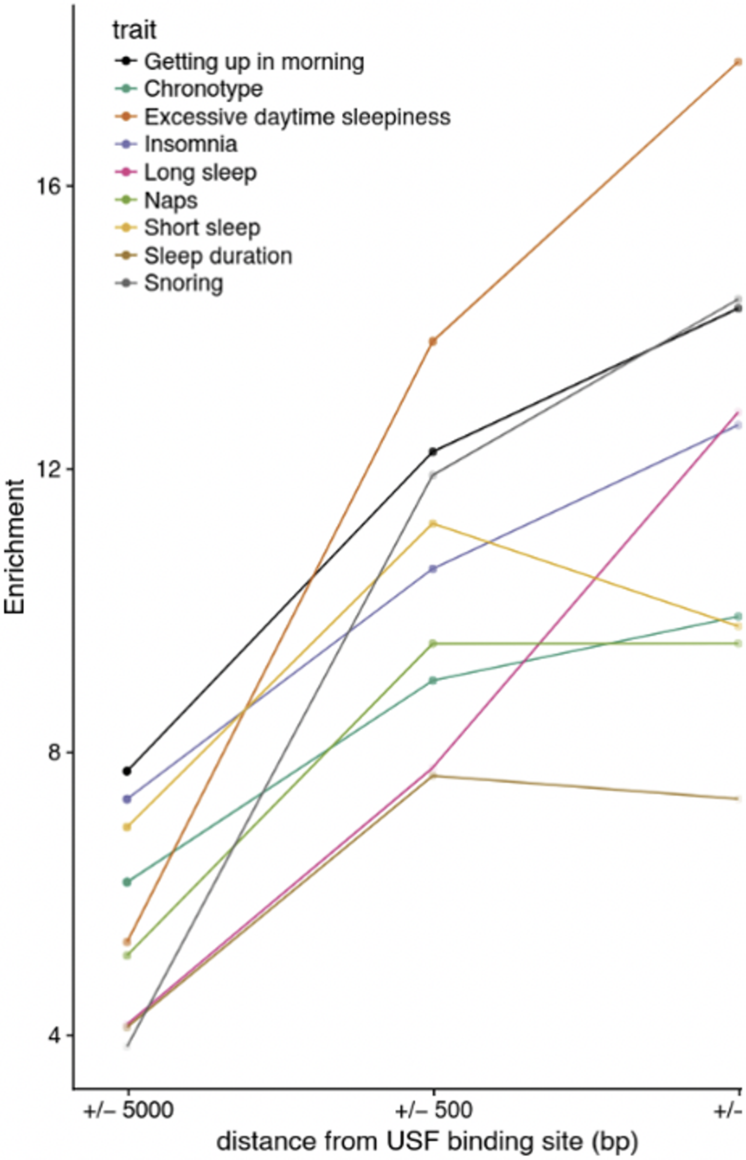


**Enrichment of signals at USF binding sites across sleep traits**. Enrichment of genome-wide association study (GWAS) signals for sleep traits, specifically insomnia and chronotype, at *USF1* and *USF2* binding sites using integrated UK Biobank GWAS and ENCODE ChIP-seq data. Evaluation of variant enrichment based on distance to the binding peak, demonstrating significantly increased enrichment for genetic variants located within 5000 bp, 500 bp or 0 bp proximity thresholds.
